# Serial Sarcomere Number Increases Following Maximal and Submaximal Isometric Training

**DOI:** 10.64898/2026.12.08.772257

**Authors:** Kathryn Chapman, Keenan MacDougall, Geoffrey A. Power

## Abstract

Isometric strength training is commonly used to improve muscle performance; however, fascicles can shorten substantially during fixed-end contractions due to muscle-tendon unit compliance. Upon activation, excessive fascicle shortening may reduce the fiber strain thought to stimulate serial sarcomere addition (SSN), suggesting contraction intensity could influence longitudinal muscle adaptation. We compared the effects of maximal and submaximal isometric training on muscle morphology and mechanical function in rats. Twenty female Sprague-Dawley rats [n=10 maximal; 261.3±18.4g, n=10 submaximal; 273.9±20.6g; age 13-19wk] completed 6 weeks of either maximal (100% maximum) or submaximal (∼50-60% maximum) isometric plantar-flexion training at an ankle angle of 70° which corresponded to the plateau region of the torque angle relationship. SSN increased in both the MG and soleus, and while not statistically different, on average there was a greater increase following maximal training (MAX; MG: ∼13%, Soleus: ∼16%; SUBMAX; MG: ∼8%, Soleus ∼4%). Both groups exhibited similar increases in active torque. However, maximal training produced greater improvements in maximal shortening velocity (∼74% vs. ∼4%), peak power (∼122% vs. ∼22%), and angular velocity at peak power (∼81% vs. ∼0.8%) compared with submaximal. Maximal isometric training produced greater improvements in velocity-dependent mechanical function, despite no statistically significant differences in longitudinal muscle growth between intensities.

## Introduction

Skeletal muscle adapts to its mechanical loading environment by rapidly regulating sarcomere addition and subtraction (Hinks et al., 2022), such that when loaded (or immobilized) at longer or shorter fascicle lengths, the muscle responds by adding or removing sarcomeres in series, respectively (Williams & Goldspink, 1973; Kirkup et al., 2026). Given the length dependence of serial sarcomere number (SSN) addition, the greatest adaptations should occur at long fascicle lengths (Uçar, 2024). However, even during fixed-end isometric contractions performed at joint angles corresponding to long fascicle lengths, muscle-tendon unit (MTU) compliance allows the fascicles to shorten when the muscle is activated and force is generated, thereby attenuating the length-dependent mechanical stimulus for sarcomerogenesis and potentially limiting increases in SSN. In this study, we investigate whether sub-maximal isometric loading may offer a more potent stimulus for SSN addition over maximal isometric training.

Recently our lab showed similar increases (+7% and +9% respectively) in SSN following 4-6 weeks of eccentric and isometric training in male rats (Rilling et al., 2026). Eccentric exercise has been recognized as a potent stimulus for sarcomerogenesis, likely due to the high forces and repeated fiber strains imposed during active lengthening (Williams et al., 1986; Rilling et al., 2025; Hinks et al., 2024; Power et al., 2025). As shown by Butterfield & Herzog (2006), the magnitude of sarcomerogenesis appears to be proportional to force production, and more closely associated with muscle fiber strain than musculotendon unit strain, suggesting that fiber-level strain may be a key regulator of longitudinal muscle growth (Butterfield & Herzog, 2006). While eccentric loading to longer muscle lengths has emerged as an effective training stimulus for sarcomerogenesis (Hinks et al., 2023; Rilling et al., 2026; Rilling et al., 2025; Power et al., 2025), it remains unclear what factors governing active force production at longer muscle lengths drives the sarcomerogenic response independent of eccentric (i.e., lengthening) contractions.

Isometric training at long muscle lengths provides a useful method for isolating the mechanical stimuli associated with force production from those imposed by active muscle lengthening. For example, Uçar et al., (2024) determined that 8-weeks of isometric training of the extensor digitorum longus (EDL) increased SSN by 12% and 32% when performed at intermediate and near-maximally stretched muscle lengths, respectively. Importantly, because force production was not quantified (Uçar et al., 2024), the authors could not distinguish the relative contributions of force and muscle strain to the observed sarcomerogenic response. Nevertheless, along with the length-dependent adaptations in SSN previously mentioned, the greater SSN adaptations observed at longer MTU lengths may suggest that sarcomere strain associated with longer fascicle operating lengths, rather than force production alone, may be a key mechanical signal regulating longitudinal muscle growth. However, an important caveat of isometric contractions is, despite being defined by fixed joint angles and nominally constant MTU length, isometric contractions are not mechanically “isometric” at the fascicle level. Due to in-series compliance, high-force isometric contractions permit substantial fascicle shortening even when joint position remains fixed (Mayfield et al., 2016; Oranchuk et al., 2019; Rassier et al., 1999; Zimmermann et al., 2024). This compliance-driven fascicle shortening reduces sarcomere strain and may blunt the mechanotransduction stimulus necessary for serial sarcomere addition, despite high external force output (Blazevich et al., 2025; Koh, 1997; Williams & Goldspink, 1978). In contrast, submaximal isometric contractions induce less tendon stretch and MTU shortening, allowing fascicles to maintain longer operating lengths while sustaining active force (MacIntosh, 2017; Zimmermann et al., 2024). Consequently, submaximal intensities may provide a more favorable mechanical loading environment for SSN adaptation by preserving sarcomere strain at longer fascicle lengths while still imposing sufficient loading.

The present study investigates whether submaximal versus maximal isometric training differentially influences serial sarcomere addition in the rat plantar flexors following six weeks of isometric resistance training. We hypothesized that submaximal isometric training would produce a greater increase in SSN than maximal intensity contractions because submaximal contractions would allow the fascicles to operate at relatively longer lengths during active force production, thereby enhancing the length-dependent mechanical stimulus for sarcomerogenesis.

## Materials and Methods

### Animals

Twenty adult female Sprague-Dawley rats [n=10 maximal (MAX); 261.3±18.4g, n=10 submaximal (SUBMAX); 273.9±20.6g] aged 10-weeks old were obtained (Charles River Laboratories, QC, Canada). Rats were housed in groups of two or three at 23°C and given a Teklad global 18% protein rodent diet (Envigo, Huntington, Cambs., UK) and water ad libitum. All protocols were approved by the University of Guelph’s Animal Care Committee (AUP #4905). Baseline pretraining mechanical testing was completed at 13 weeks of age, then training commenced ∼3 days later, occurring 2 days/week (Monday and Thursday) for a total of 12 sessions over 6 wk. Rats have an ∼4-fold greater metabolic rate than humans, making this training program similar to 6 months in humans. Six days following the final training session, post-training mechanical testing was conducted. This timing is consistent with previous work demonstrating that a 1-week recovery period is sufficient to ensure full recovery of muscle function following repeated exercise bouts (Butterfield & Herzog, 2006). All training and mechanical testing were conducted on the left leg with the right leg acting as an internal control for muscle wet mass, and physiological cross-sectional area (PCSA), and SSN in accordance with previous studies (de la Tour et al., 1979; Heslinga et al., 1993; Hinks et al., 2024; Kinney et al., 2017; Williams & Goldspink, 1978 ). The soleus and medial gastrocnemius (MG) muscles were fixed and then dissected for SSN determinations on both legs as described below (Hinks et al., 2024; Williams & Goldspink, 1978).

### Mechanical Testing

Rats were anesthetized with inhaled isoflurane and maintained at a surgical plane of anesthesia (typically achieved within 3-5 minutes) for the duration of all testing sessions. Once the left hindlimb was shaved using a hand-held electric razor, the foot was secured to a force transducer/length controller via a custom foot pedal using adhesive tape, with the knee fixed at an angle of ∼90° for the remainder of the session (Figure. 1B). Mechanical testing was performed over two consecutive days at both pre- and post-training timepoints. On Day 1 of mechanical pre-testing, maximal active plantar flexion torque was determined at an ankle angle of 70° (full plantar flexion = 180°) using transcutaneous stimulation (frequency = 100 Hz, pulse duration = 0.1 ms, train duration = 500 ms) delivered by a 701C High-Powered, Bi-Phase Stimulator (Aurora Scientific, Aurora, ON, Canada) transmitted through a custom-made electrode and used throughout the remainder of the testing session. To determine the active torque, the baseline (passive torque) was subtracted from the maximum total torque value during stimulation (Anderson et al., 2007; Rilling et al., 2025; Hinks et al., 2025). Prior to each testing and training session, optimal stimulation current was found using a 500ms, 100Hz contraction (pulse duration = 0.1ms) performed at 70° until active torque reached a plateau; the resulting current (50-90 mA) was then used for the remainder of the session.

**Figure 1.**
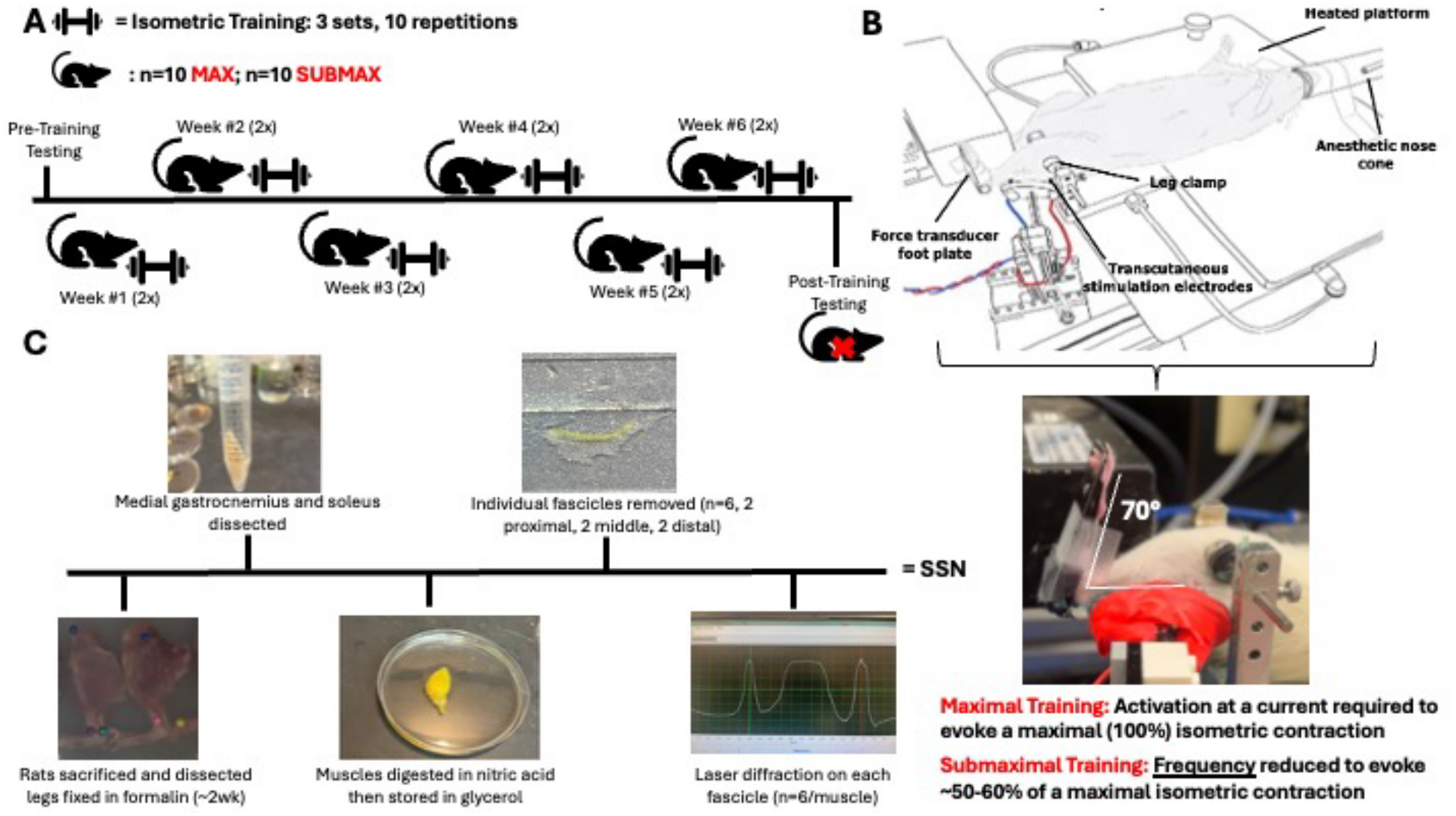
Experimental set up and timeline. **(A)** Experimental timeline showing mechanical testing. **(B)** Rat positioned supine on a heated plate, with the left foot secured to a foot pedal connected to a force transducer. Electrical stimulation was used to evoke plantarflexion contractions, with the knee fixed and the ankle angle maintained at 70° for all training contractions. **(C)** Experimental timeline outlining procedure for morphological analysis.

For the determination of the torque-angular velocity-power relationship, 200ms dynamic contractions were evoked at 200Hz (pulse duration = 0.1ms) (De Haan, 1998) from an initial ankle angle of 70° against isotonic load clamps corresponding to 5%, 15%, 25%, 35%, 45%, 55%, 65%, and 75%, 85%, and 120% of the prior 200Hz isometric reference contraction. Isotonic load clamp contractions started by rotating the ankle to 110° with the order of loads randomized using an automated randomization application, and two minutes of rest separated each contraction to minimize fatigue. The estimated maximum shortening velocity at zero load (V_max_), maximum power (torque multiplied by angular velocity), and torque and velocity at peak power were determined by fitting the measured torque and angular velocity values to a rectangular hyperbolic curve:

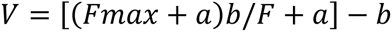

With F_max_ being the maximum isometric torque at 70°, F and V representing the isotonic load clamp’s torque and angular velocity, respectively, and *a* and *b* representing Hill’s thermodynamic constants with the units of torque (N·m) and velocity (°/s), respectively (Anderson et al., 2007). All curve-fitting was performed in Prism 11 using least-squares error optimization. On day 2 of mechanical pre-testing, optimal stimulation intensity was established as described previously prior to evaluating passive torque-angle properties. Passive torque measurements were recorded to gain insight on adaptations in muscle passive properties, and were obtained at ankle angles of 70°, 75°, 80°, 90°, 100°, and 110° with 2 minutes of rest separating each contraction.

### Maximal Isometric Resistance Training

Maximal isometric resistance training consisted of 3 sets of 10 fixed-end isometric contractions. Prior to each training session, the optimal stimulation current for maximal tetanic contractions was determined as described above and maintained throughout the session. Maximum isometric torque was recorded for each training session to track changes in muscle strength throughout the training period. Each repetition consisted of 1) a 1000-ms isometric activation at 70°, and 2) 10s seconds of rest before the next repetition. Two minutes of rest between sets was provided. The 70° joint angle corresponds to the longest physiological muscle length that our setup was able to achieve.

### Submaximal Isometric Resistance Training

Submaximal isometric training was performed identically to the maximal isometric training condition, except for the stimulation intensity. Prior to each training session, optimal stimulation intensity was established as described above and maintained throughout the training session. Stimulation frequency was then reduced from the maximal condition (100Hz) to ∼25-40Hz to produce ∼50-60% of maximal isometric torque while maintaining maximal stimulation current (Figure. 2). This approach was intended to modulate force output primarily through differences in temporal summation, rather than through reductions in motor unit activation, thereby allowing force to vary while maximizing the population of stimulated muscle fibers (Kesar et al., 2007; Fuglevand et al., 1999). Extensive piloting was performed to inform the selection of the submaximal intensity. Ultrasound imaging was used to assess fascicle shortening at multiple stimulation intensities (ex. 50%, 60%, 70% and 100% of maximal isometric torque), allowing estimation of the magnitude of shortening under load. The ∼50-60% contraction intensity produced ∼12% MTU shortening compared with ∼16% during maximal contractions, corresponding to ∼25% less shortening than the maximal condition when compared to resting lengths.

**Figure 2.**
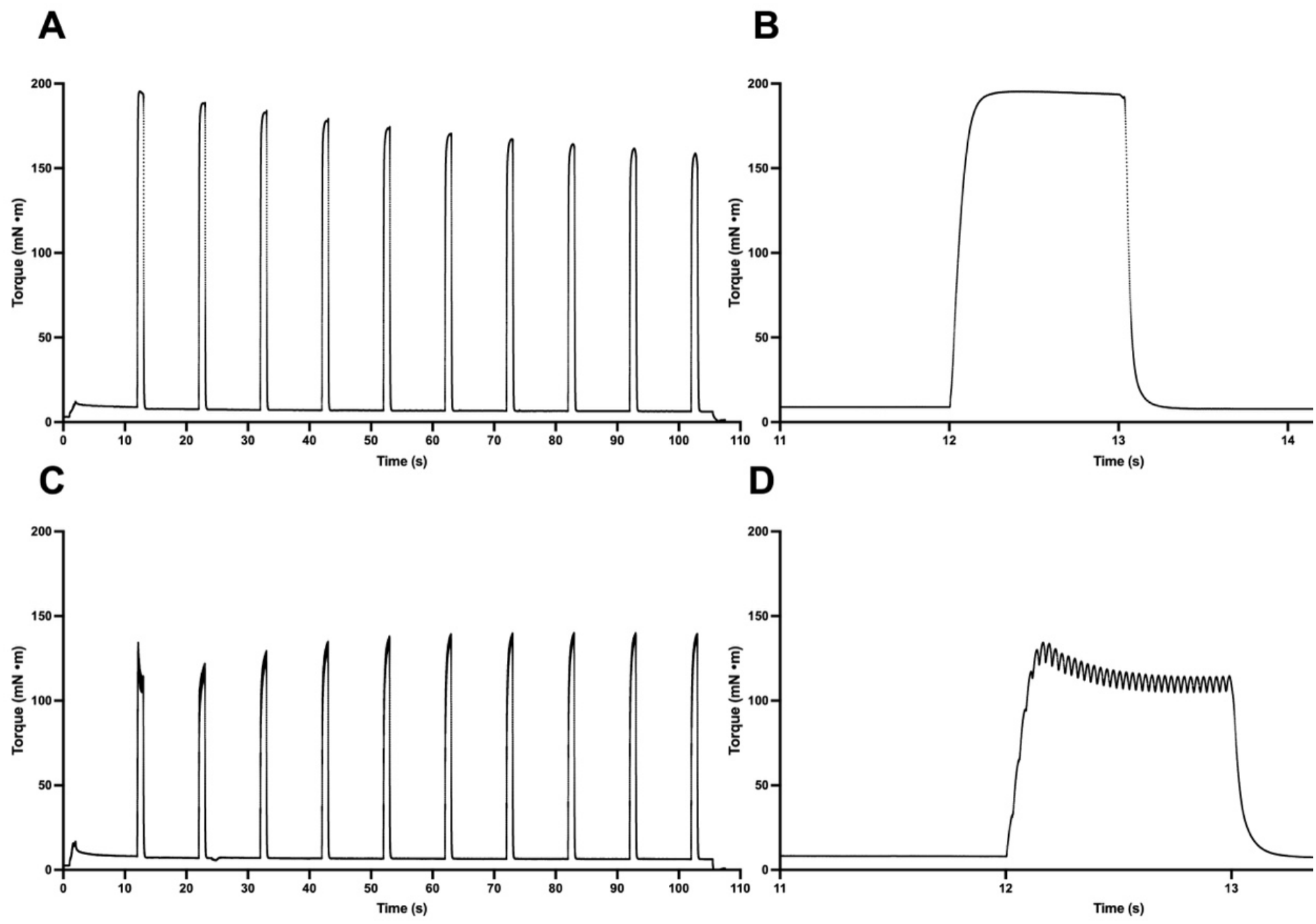
Representative raw torque traces for maximal and submaximal training protocols. **A**: Representative torque-time trace for a full set of 10 repetitions in the maximal group. **B**: Representative torque-time trace for a single repetition in the maximal group. **C**: Representative torque-time trace for a full set of 10 repetitions in the submaximal group training at 35Hz. **D**: Representative torque-time trace for a single repetition in the submaximal group training at 35Hz.

### Serial Sarcomere Number Determination

Following their final mechanical testing session, all rats were sacrificed the same day via isoflurane anesthetization followed by CO_2_ asphyxiation and cardiac puncture. The hindlimbs were amputated, skinned and fixed in 10% phosphate-buffered formalin with the ankle pinned at 90°. After fixation for 2 weeks, the soleus and MG were dissected off the lower leg, weighed, then re-submerged in formalin until the commencement of SSN estimations. To commence the process of architectural measurements, the muscles were rinsed with phosphate-buffered saline, then digested in 30% nitric acid for 6-8 h to remove connective tissue and allow for individual muscle fascicles to be teased out.

For each muscle, two fascicles were obtained from each of the proximal, middle, and distal regions (i.e., n = 6 fascicles total per muscle) from deep and superficial regions. The SSN and fascicle length (FL) values were averaged across these six fascicles for the analysis and reporting of data. Dissected fascicles were placed on glass microslides (VWR International, USA), then FLs were measured using ImageJ software (version 1.53f, National Institutes of Health, USA) from pictures captured by a level, tripod-mounted digital camera, with measurements calibrated to a ruler in plane with the fascicles. Sarcomere length (SL) measurements were taken at n = 6 different locations proximal to distal along each fascicle via laser diffraction (Coherent, Santa Clara, CA, USA) with a 5-mW diode laser (∼1 mm beam diameter, 635 nm wavelength) and custom LabVIEW program (Version 2011, National Instruments, Austin, TX, USA), for a total of n = 36 SL measurements per muscle. For each fascicle, the six SL measurements were averaged to obtain a value of average SL. Given the laser diameter of ∼1 mm, one SL measurement itself represents an average of hundreds to thousands of SLs. Our total quantity of SL and FL measurements is consistent with previous studies. For each fascicle, the six SL measurements were averaged to obtain a single value of average SL.

Serial sarcomere number of each fascicle was calculated as:

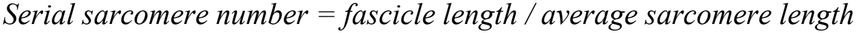

### Determination of Physiological Cross-Sectional Area

To gain further insight on changes in muscle contractile tissue in parallel, we calculated physiological cross-sectional area (PCSA; in cm2) using the equation:

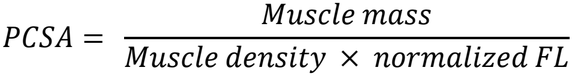

Muscle density was assumed to be 1.112 g/cm^3^. Normalized FL was calculated using FL of dissected fascicles and measured SL in the equation:

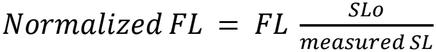

SLo represents optimal SL of rat muscle, assumed to be ∼2.7μm based on previous literature.

### Statistical Analyses

All statistical analyses were performed in Graphpad Prism version 11.1.0 (Graphpad Software, Boston, USA). Normality of data was confirmed using Shapiro–Wilk tests. Differences in SSN, SL, FL, muscle wet weight, and PCSA between the trained and untrained leg were assessed by two-way repeated-measures analysis of variance (ANOVA) [Group (SUBMAX, MAX) × Training (Trained leg, Untrained leg). Differences in peak power were also assessed via two-way repeated measures ANOVA [Group (SUBMAX, MAX) × Time (Pre-training, Post-training)]. Repeated-measures ANOVAs assessed training-induced changes in active isometric torque, and passive torque [Group (MAX, SUBMAX) × Ankle Angle (70°, 75°, 80°, 90°, 100°, 110°) × Training (Pre, Post)]. A Greenhouse–Geisser correction for sphericity was applied for all ANOVAs where appropriate, and a Bonferroni correction was applied to all pairwise comparisons. Significance was set at α = 0.05. Effect size (η^2^p) is reported for all ANOVA effects and interactions. Cohen’s *d* was additionally calculated for post hoc pairwise comparisons following significant interactions to quantify the magnitude of between-group differences. Observed power analyses were calculated using G*Power (version 3.1.9.6; Heinrich Heine University Düsseldorf, Düsseldorf, Germany).

## Results

### Data Exclusion

One rat from the maximal training group experienced complications following the final post-training session, was sacrificed, and was subsequently excluded from all mechanical analyses such that MAX, n=9; however, the soleus and MG were successfully harvested and were therefore retained for morphological analyses, such that MAX, n=10. All submaximal group analyses reflect the full cohort.

### Morphological Training Adaptations

#### Medial Gastrocnemius

In the Medial Gastrocnemius, SSN increased ∼13% in the MAX group and ∼4% in the SUBMAX group following isometric resistance training. There was an effect of training (P = 0.0190; η^2^p = 0.270; 90% CI [0.027, 0.48]), and no effect of group (P = 0.4277; η^2^p= 0.0352; 90% CI [0, 0.23]) nor training × group interaction (P = 0.1495; η^2^p = 0.112; 90% CI [0, 0.33]; Figure. 3A). Medial Gastrocnemius FL and SL measurements from which SSN values were calculated from are shown in Supplemental Figure S1.

**Figure 3.**
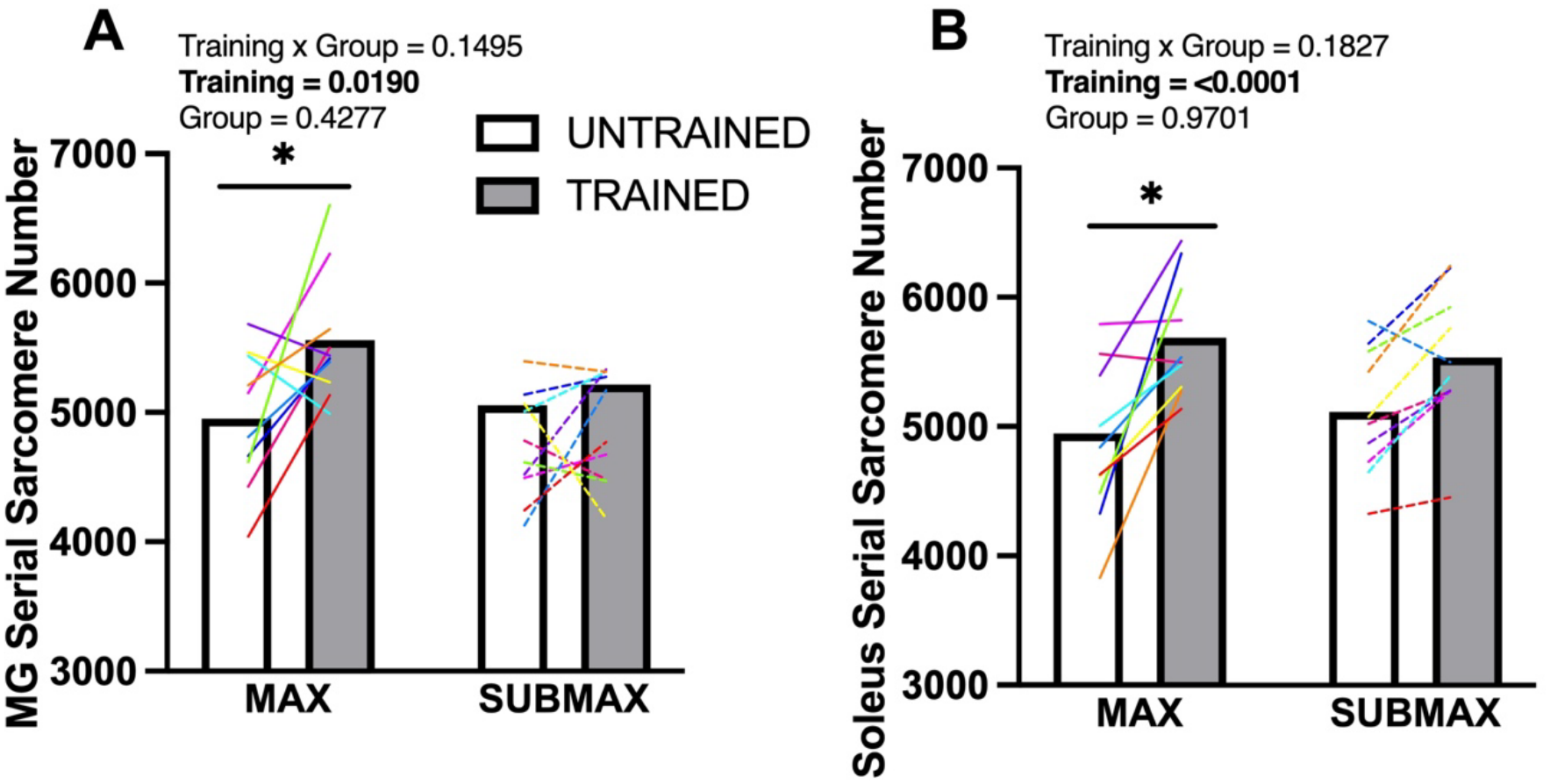
Changes in serial sarcomere number in the medial gastrocnemius (MG; **A**) and soleus (**B**) between pre- and post-training in the MAX and SUBMAX groups (n=10/group). White bars represent MAX training, and shaded bars represent SUBMAX training. Multicolored lines represent individual rats. MAX, maximal training; SUBMAX, submaximal training. * Indicating P < 0.05.

MG wet weight showed no training × group interaction (P = 0.7293; η^2^p = 0.0068; 90% CI [0, 0.15]), nor effect of group (P = 0.3737; η^2^p = 0.0441; 90% CI [0, 0.25]; Figure. 4A). On average, wet weight in the MG was ∼2-5% higher in the trained leg across both groups, but this change was not significant (P = 0.6598; η^2^p = 0.0110; 90% CI [0, 0.17]). MG PCSA showed no training × group interaction (P = 0.7059; η^2^p = 0.0081; 90% CI [0, 0.16]), no main effect of training (P = 0.3110; η^2^p = 0.0569; 90% CI [0, 0.27]), and no main effect of group (P = 0.1815; η^2^p = 0.0969; 90% CI [0, 0.32]; Figure. 4C).

**Figure 4.**
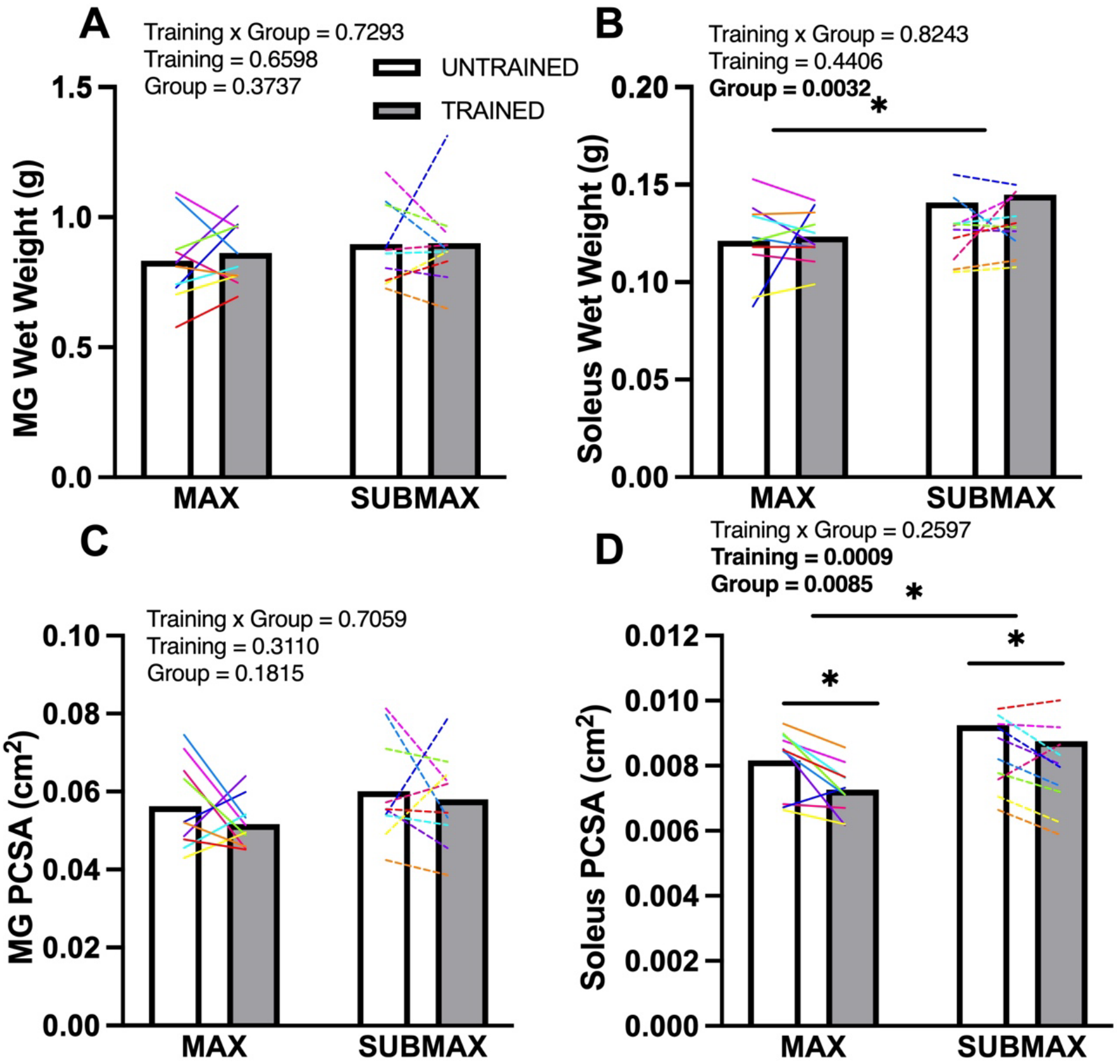
Changes in wet weight of the MG (**A**) and soleus (**B**), and physiological cross-sectional area (PCSA) of the MG (**C**) and soleus (**D**) between the untrained (right; white bars) and trained (left; shaded bars) leg in the MAX and SUBMAX groups (n=10/group). Multicolored lines represent individual rats with solid lines representing MAX and dashed lines representing SUBMAX. * Indicating P < 0.05.

#### Soleus

Soleus SSN increased ∼16% in the MAX group and ∼8% in the SUBMAX group. There was a main effect of training (P = <0.0001; η^2^p = 0.581; 90% CI [0.28, 0.71]; Figure. 3B), but no training × group interaction (P = 0.1827; η^2^p = 0.096; 90% CI [0, 0.32]), and no main effect of group (P = 0.9701; η^2^p = 0.00008; 90% CI [0, 0]). Soleus FL and SL measurements from which SSN values were calculated from are shown in Supplemental Figure S1.

Soleus wet weight increased ∼3-4% on average in the trained leg across both groups, however this was insignificant (P = 0.4406; η^2^p = 0.0334; 90% CI [0, 0.23]; Figure. 4B). There was an effect of group (P = 0.0032; η^2^p = 0.390; 90% CI [0.097, 0.58]), and no interaction of training × group (P = 0.8243; η^2^p = 0.0028; 90% CI [0, 0.11]). Soleus PCSA decreased (effect of training, P = 0.0009; η^2^p = 0.467; 90% CI [0.16, 0.63]; Figure. 4D). There was a main effect of group (P = 0.0085; η^2^p = 0.327; 90% CI [0.056, 0.53]), but no interaction of training × group (P = 0.2597; η^2^p = 0.070; 90% CI [0, 0.28])

### Mechanical Training Adaptations

#### Training-induced changes in active torque

Active torque was assessed throughout the 12 training sessions and was shown to increase across the 6-week training period (main effect of time, P = <0.0001; η^2^p = 0.712; 90% CI [0.61, 0.75]; Figure 5). However, the change in active torque across the training period did not differ between the MAX and SUBMAX groups, as indicated by the lack of a significant time × group interaction (P = 0.2275; η^2^p = 0.0766; 90% CI [0, 0.13]). There was also no main effect of group (P = 0.8324; η^2^p = 0.0027, 90% CI [0, 0.114]).

**Figure 5.**
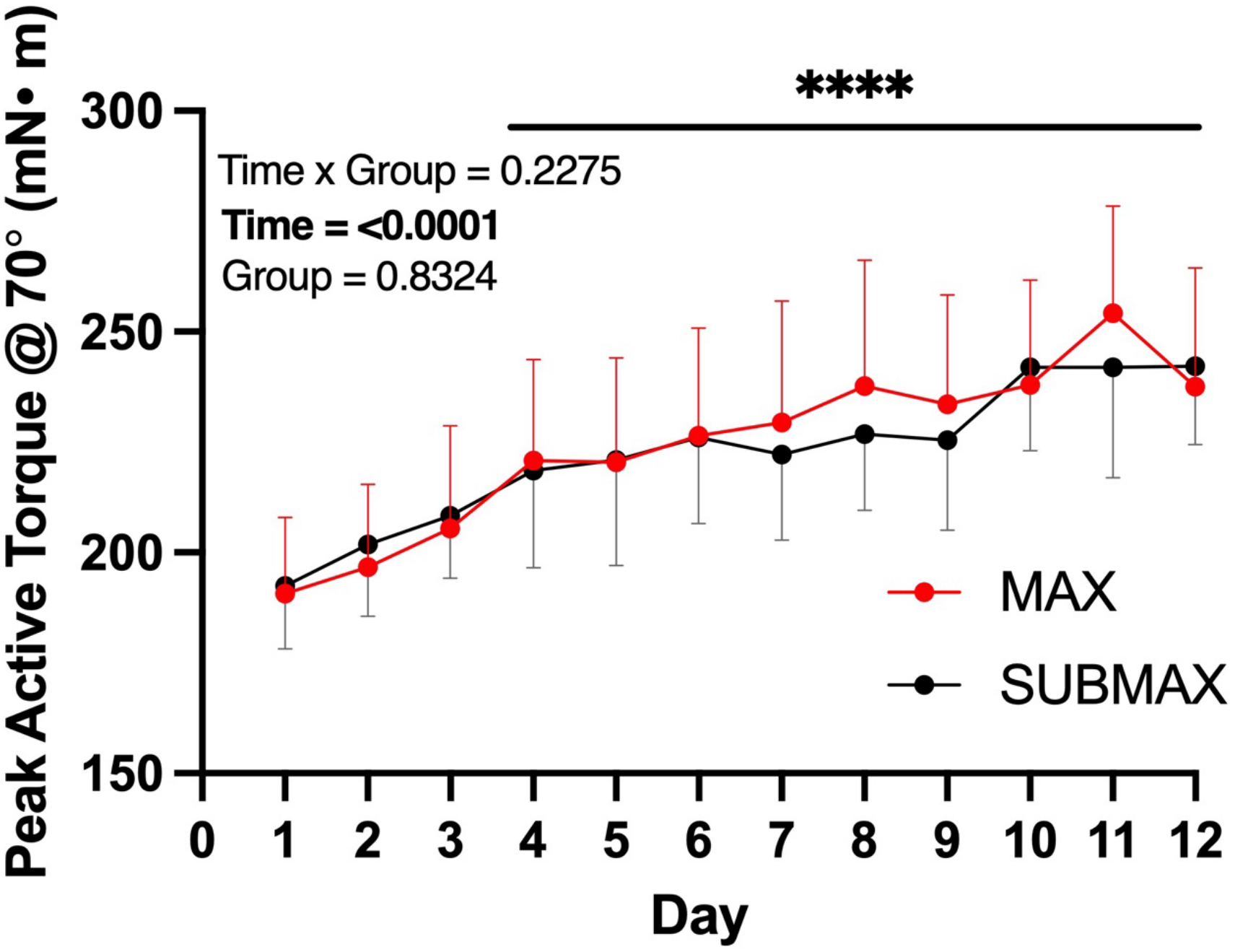
Training-induced changes in active plantarflexor torque measured at 70° across the 12 training sessions in the MAX and SUBMAX groups. Data are shown as means ± SD. MAX (n=9) training is shown in red, and SUBMAX (n=10) training is shown in black. **** Indicating significantly greater torque on days 4-12 compared with day 1 (P < 0.0001). Data are presented as means ± SD.

#### Active torque

There was a significant main effect of ankle angle (P = <0.0001; η^2^p = 0.912; 90% CI [0.88, 0.92]), with active torque significantly increasing with dorsiflexion from 100° to 90°, 90° to 80°, 80° to 75°, and 75° to 70° (P ≤ 0.0018), with no significance difference from 110° to 100° (P = >0.9999). There was also an effect of training (P = <0.0001; η^2^p = 0.797; 90% CI [0.59, 0.86]; Fig. 6A), indicating change in active torque from pre- to post-training in both groups. There was no effect of group (P = 0.4617; η^2^p = 0.0323; 90% CI [0, 0.231). Additionally, there were no significant angle × training (P = 0.6825; η^2^p = 0.0273; 90% CI [0, 0.089]), angle × group (P = 0.2140; η^2^p = 0.0787; 90% CI [0, 0.13]), training × group (P = 0.6809; η^2^p = 0.0102; 90% CI [0, 0.17]), or angle × training × group interactions (P = 0.3470; η^2^p = 0.0618; 90% CI [0, 0.15]).

**Figure 6.**
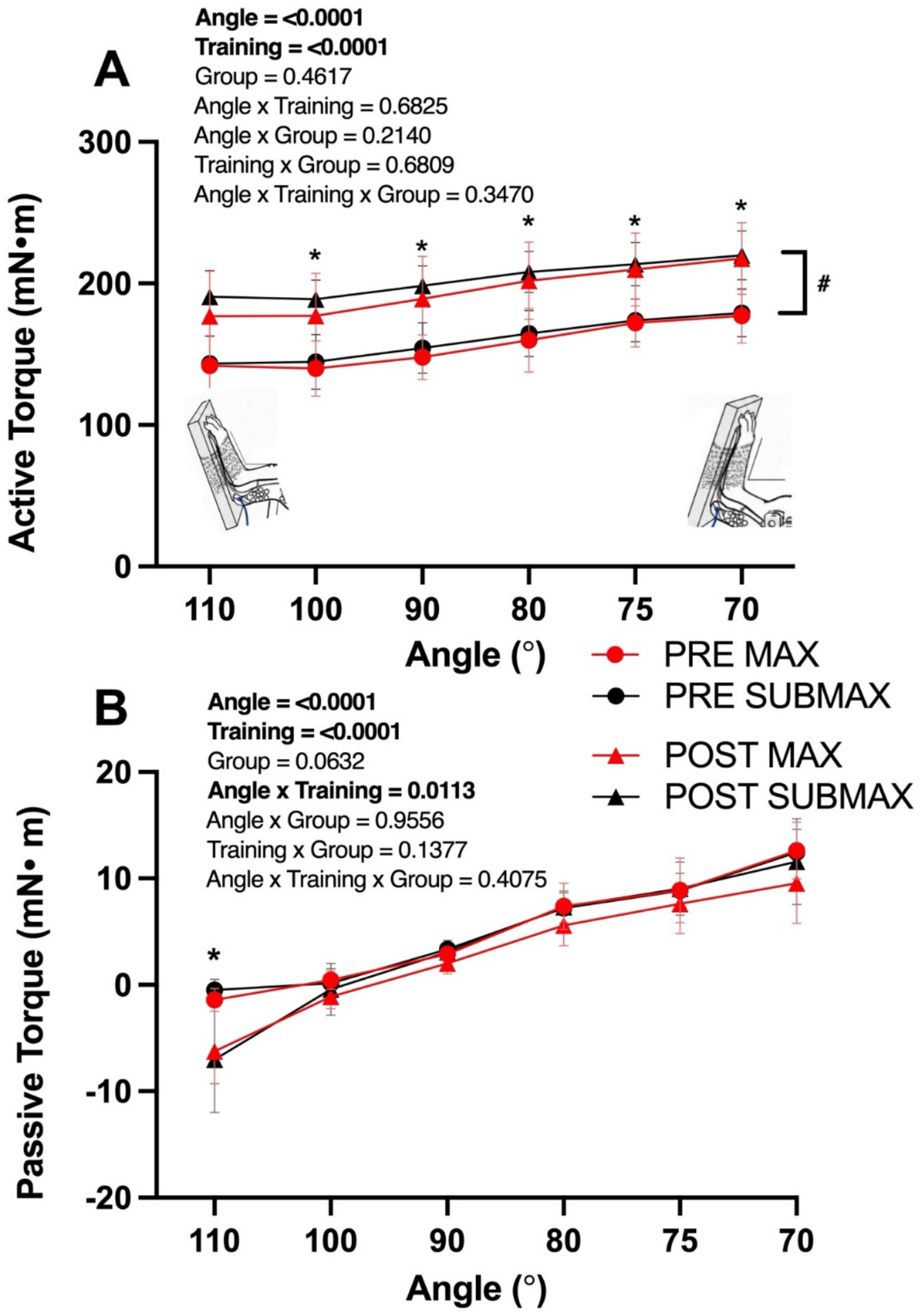
Changes in active torque (**A**) and passive torque (**B**) measured across ankle angles of 70°, 75°, 80°, 90°, 100°, and 110° before and following training. Red circles represent pre-training MAX, black circles represent pre-training SUBMAX, red triangles represent post-training MAX, and black triangles represent post-training SUBMAX. A: * Indicating a significant increase in active torque from the preceding ankle angle (P < 0.05), and # indicates a significant increase in active torque from pre- to post-training across both groups (P < 0.05). B: * Indicating a significant pre- to post-training difference in passive torque at 110° (P < 0.05). MAX (n = 9) and SUBMAX (n =10). Data are shown as means ± SD.

#### Passive torque

There was an angle × training interaction (P = 0.0113; η^2^p = 0.276; 90% CI [0.041, 0.46]), with passive torque significantly differing from pre- to post-training at 110°. There was also an effect of ankle angle (P = <0.0001; η^2^p = 0.933; 90% CI [0.90, 0.94]) and an effect of training (P = <0.0001; η^2^p = 0.689; 90% CI [0.42, 0.79]; Fig. 6B). There was no significant effect of group (P = 0.0632; η^2^p = 0.188; 90% CI [0, 0.42]), and no angle × group (P = 0.9556; η^2^p = 0.012; 90% CI [0,0]), training × group (P = 0.1377; η^2^p = 0.125; 90% CI [0, 0.35]), or angle × training × group (P = 0.4075; η^2^p = 0.0465; 90% CI [0, 0.21]) interactions.

#### Force-Velocity-Power Relationships Vmax

Vmax demonstrated a significant time × group interaction (P = 0.0015; η^2^p = 0.458; 90% CI [0.14, 0.63]). Vmax increased by ∼74% from pre- to post training in the MAX group (P = 0.0002; *d* = 1.46; 95% CI [0.34, 2.4]; Figure. 7B), whereas Vmax changed by ∼4% in the SUBMAX group, with no significant pre-to post-training difference (P = >0.999; *d* = 0.15; 95% CI [-0.74, 1.0]). The groups did not differ at baseline (P = > 0.999; d = 0.37; 95% CI [-0.56, 1.3]); however, Vmax was significantly greater in the MAX group than the SUBMAX group following training (P = 0.0091; *d* = 1.23; 95% CI [0.17, 2.1]).

**Figure 7.**
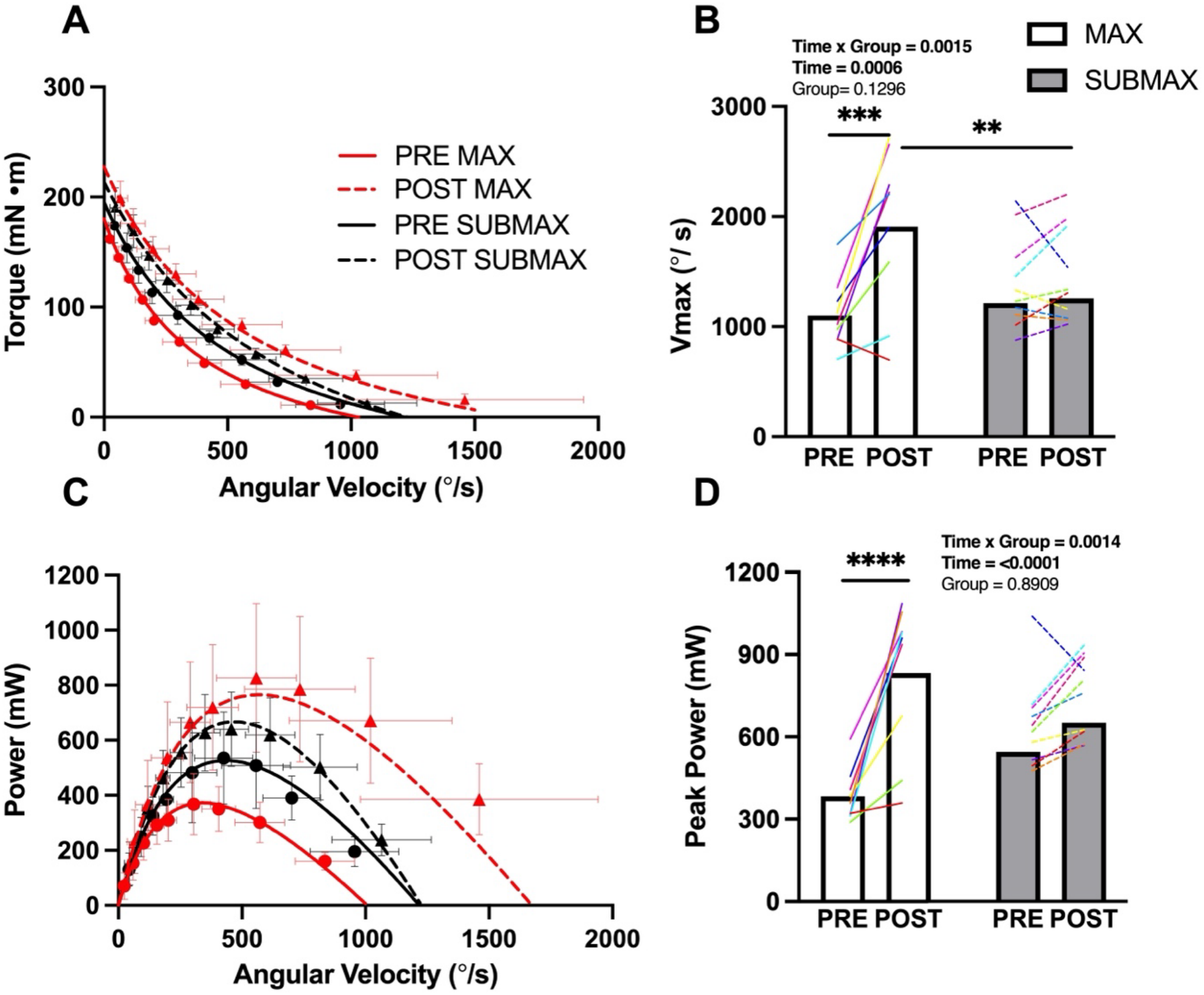
Force-velocity and power-velocity relationships before and following training. The force-velocity relationship (**A**), changes in maximal shortening velocity (Vmax; **B**), power-velocity relationship (**C**), and changes in peak power (**D**). Multicolored lines represent individual rats, with solid lines representing MAX and dashed lines representing SUBMAX. MAX (n = 9) and SUBMAX (n=10). ** Indicating P < 0.01, ** P < 0.001, **** P <0.0001. Force-velocity and power-velocity data are presented as means ± SD.

#### Peak Power

Peak power demonstrated a significant time × group interaction (P = 0.0014; η^2^p = 0.461; 90% CI [0.15, 0.63]). Peak power increased by ∼122% from pre- to post-training in the MAX group (P = <0.0001; *d* = 2.21; 95% CI [0.91, 3.3]; Fig. 7D), whereas peak power changed by ∼22% in the SUBMAX group, with no significant pre- to post-training difference (P = 0.4235; *d* = 0.69; 95% CI [-0.25, 1.55]). The groups did not differ at baseline (P = 0.2258; *d* =1.20; 95% CI [0.15, 2.1]) or following training (P = 0.1364; *d* = 0.85; 95% CI [-0.14, 1.7]).

#### Angular Velocity at Peak Power

Angular velocity at peak power demonstrated a significant time × group interaction (P = 0.0091; η^2^p = 0.338; 90% CI [0.056, 0.54]; Figure. 8B). Angular velocity at peak power increased by ∼81% from pre- to post-training in the MAX group (P = 0.0038; *d* = 1.42; 95% CI [0.30, 2.4]), whereas it changed by ∼0.8% in the SUBMAX group, with no significant pre-to post-training difference (P = >0.999; *d* = 0.036; 95% CI [-0.84, 0.91]). The groups did not differ at baseline (P = > 0.999; *d* = 0.63; 95% CI [-0.33, 1.5]), whereas angular velocity at peak power was significantly greater in the MAX group than the SUBMAX group following training (P = 0.0407; *d* = 1.03; 95% CI [0.01, 1.93]). Together, these findings suggest that the ∼122% increase in peak power in the MAX group was likely driven by an increase in angular velocity at peak power, potentially resulting from a greater number of serial sarcomeres.

**Figure 8.**
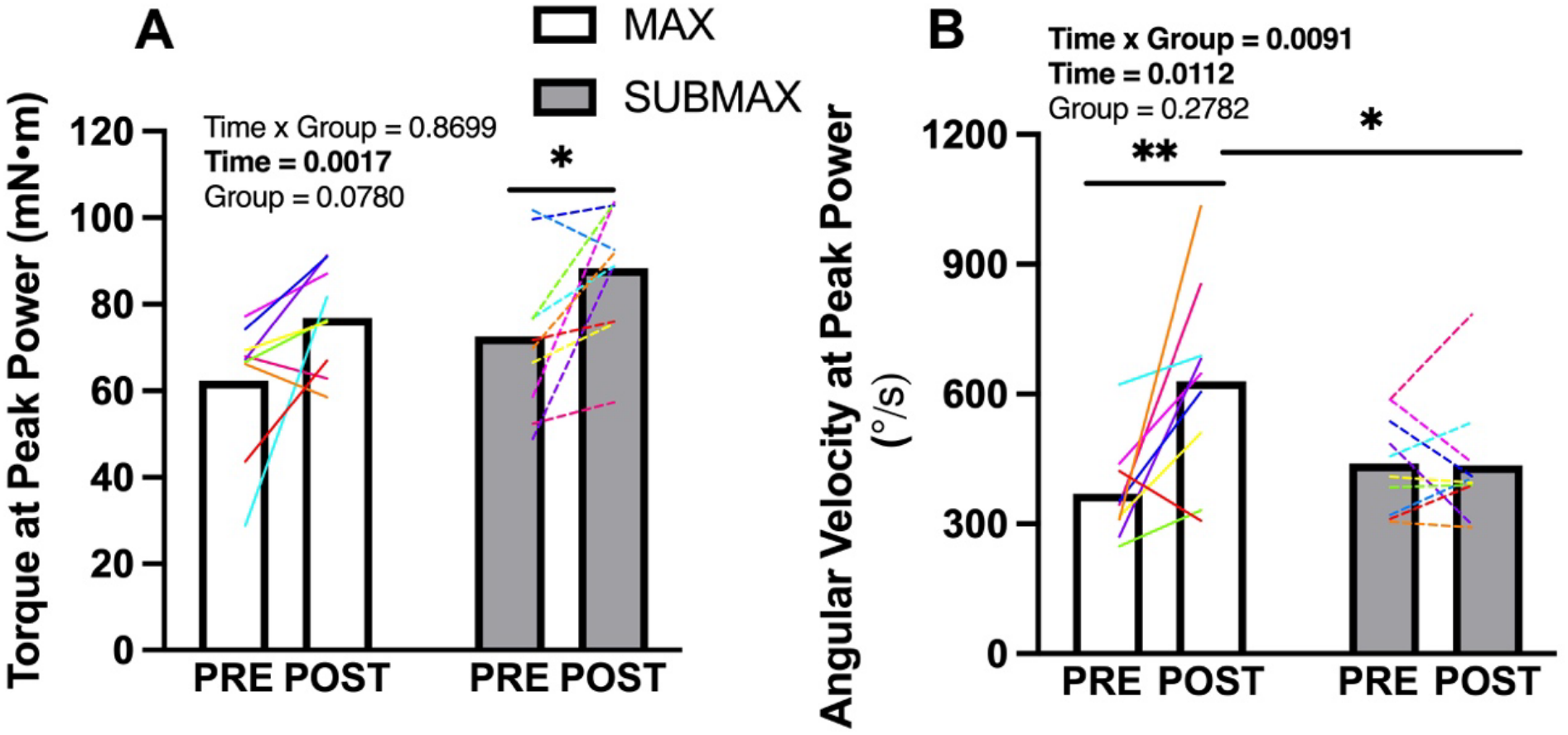
Changes in torque at peak power (A) and angular velocity at peak power (B) between pre- and post-training in the MAX and SUBMAX groups. Multicolored lines represent individual rats, with solid lines representing MAX and dashed lines representing SUBMAX. MAX (n=9) and SUBMAX (n=10).

#### Torque at Peak Power

Torque at peak power increased following training with a main effect of time (P = 0.0017; η^2^p = 0.449; 90% CI [0.14, 0.62]; Figure. 8A) and no effect of group (P = 0.0780; η^2^p = 0.171; 90% CI [0, 0.40]). There were similar changes observed in both groups, as indicated by the absence of a significant time × group interaction (P = 0.8699; η^2^p = 0.0016; 90% CI [0, 0.09]).

## Discussion

In the present study, we investigated the effects of submaximal and maximal isometric plantar flexor training on longitudinal muscle growth and mechanical function. We hypothesized that submaximal training would produce greater SSN adaptations than maximal training, as lower forces would allow for training at longer fascicle lengths. Contrary to our hypothesis, SSN increased with training in both the MAX (∼13-16%) and SUBMAX (∼4-8%) (Figure. 3) groups, and while not statistically different, on average there was a greater increase following maximal training. However; mechanically, maximal training produced significantly greater improvements in Vmax, angular velocity at peak power, and peak power outcomes that would be expected to track with longitudinal growth. Although we could not statistically distinguish SSN adaptations between groups, the pattern across mechanical and morphological outcomes favors maximal training as the more effective stimulus for longitudinal growth.

### Mechanical Adaptations

The increase in active torque following training was characterized by a relatively parallel upward shift in the torque-angle relationship, rather than a change in its shape or a shift in the angle of peak torque. Longitudinal growth through SSN addition would theoretically increase the range of optimal muscle lengths for force production, potentially broadening the torque-angle relationship toward longer muscle lengths. However, such a shift was not evident in the present study. Torque continued to increase at the ankle angle corresponding to the longest muscle length tested (70°), with no discernible descending limb of the torque-angle relationship. This suggests that the tested range (owing to both anatomical and mechanical limitations) did not extend sufficiently far along the muscle length to capture the decline in active torque associated with reduced actin-myosin filament overlap at longer sarcomere lengths (i.e., descending limb). Additionally, the absence of corresponding increases in muscle wet weight or PCSA provides little evidence that the increase in active torque was attributable to radial hypertrophy.

Passive force in muscle arises primarily from titin within sarcomeres and from collagenous extracellular matrix (ECM) (Whitehead et al., 2001; Kjær, 2003). An increase in SSN could reduce passive force at a given whole-muscle length, as the same length change is distributed across more sarcomeres, thus shortening the average sarcomere length and therefore titin/ECM strain (MacIntosh & MacNaughton, 2005; Kjær, 2003). In the current study, significant reductions in passive torque were limited to the shortest muscle lengths tested (110°) in both groups. Although negative torque values at the shortest lengths make interpretation more challenging, a significant post-training reduction in passive torque as still evident when the ANOVA was repeated using only angles from 70° to 100°. While speculative, this may be because at longer lengths (i.e 70°) the contribution of the ECM may limit the extent to which sarcomere-level adaptations are reflected in whole-muscle passive torque.

The most informative mechanical finding linking with morphological was the divergence in maximal shortening velocity (Vmax) between groups. Vmax increased markedly following MAX (∼74%) but exhibited little change following SUBMAX (∼4%). The increase in Vmax indicates that the higher-force, higher-frequency contractions provided a stimulus that was more effective at improving the muscle’s capacity to shorten rapidly. These increases in the muscles’ maximal shortening velocity were accompanied by similar relative changes in angular velocity at peak power, with MAX improving ∼81% versus ∼0.8% in SUBMAX, and torque at peak power increasing over time regardless of group. Considering the similar improvements in isometric torque and torque at peak power between groups, the greater increases in peak power in MAX (∼122%) compared to SUBMAX (∼22%) appears to be driven primarily by an increase in angular velocity rather than a uniquely greater torque response at peak power. Longitudinal growth is one plausible contributor to this velocity-related adaptation.

### Morphological Adaptations

SSN increased in both the MG and soleus, and while not statistically different, on average there was a greater increase following MAX than SUBMAX (MG: ∼13% vs. ∼4%; Soleus: ∼16% vs. ∼8%). Adding sarcomeres in series can increase whole-fiber shortening velocity, as sarcomeres in series shorten concurrently along the fiber (Hinks et al., 2022). Thus, while not statistically different between groups, the greater average increase in SSN following MAX training is directionally consistent with its greater improvements in Vmax and angular velocity. However, the absence of significant SSN interactions precludes attributing these mechanical differences to greater sarcomere addition, and direct evidence linking longitudinal growth to increased Vmax at the joint level remains limited (Hinks et al., 2022). Both muscles also exhibited increases in FL without corresponding changes in SL, suggesting that longitudinal adaptations were primarily attributable to SSN driven fascicle elongation rather than changes in sarcomere length (Supplemental Figure S1). The 16% increase in SSN for the soleus is slightly higher than the ∼9% increase in SSN following isometric training in male rats previously reported by our laboratory (Rilling et al., 2026). Furthermore, Uçar et al. (2024) reported greater SSN increases for the EDL following isometric training at a long muscle length (170°) than at an intermediate length (90°; ∼32% vs. ∼12%). Notably, their intermediate-length condition more closely resembled the muscle length used in the present study (70°), which should also be considered as more of an intermediate rather than a long muscle length Soleus PCSA decreased following training (Fig. 3D), whereas MG PCSA was unchanged (Figure. 3C). PCSA is calculated as muscle mass divided by the product of muscle density and normalized fascicle length (as described above). If fascicle length and muscle mass increase in proportion to one another, PCSA is unchanged. If fascicle length increases more than muscle mass, PCSA necessarily decreases. As wet weight showed negligible effects of training in either muscle, the decrease in soleus PCSA is consistent with longitudinal growth in the absence of radial growth, rather than muscle atrophy. The unchanged MG PCSA may reflect a smaller magnitude of fascicle elongation, relatively greater increases in muscle mass, or greater inter-individual variability. Increased SSN therefore does not necessarily lead to reduced PCSA, as the outcome depends on whether changes in muscle mass keep pace with fascicle elongation.

The original hypothesis was that SUBMAX would produce greater longitudinal growth than MAX because of a potential contraction induced length-dependent training response, whereby reduced force production would limit tendon deformation and fascicle shortening during contraction. One proposed mechanism through which this length-dependent response may occur is through differences in passive force experienced by the muscle fibers. As a muscle shortens, passive force decreases, with the magnitude of this reduction dependent on active force production and the muscle’s position along the passive force-length relationship (MacIntosh & MacNaughton, 2005). Accordingly, the greater fascicle shortening during MAX contractions may have produced greater reduction in passive force compared with SUBMAX. However, this effect is greatest when passive force is initially high and substantial muscle shortening occurs. In our current training model, passive torque remained relatively low across the tested ankle positions, and the difference in MTU shortening between intensities was modest (∼12% SUBMAX versus ∼16% MAX in pilot measurements). Consequently, the combination of relatively low passive force and limited differences in shortening may not have produced a sufficiently different passive mechanical stimulus between groups to elicit distinct longitudinal adaptations. Tendon compliance may have further influenced this relationship by determining the extent to which MTU deformation was accommodated by tendon elongation rather than fascicle shortening.

Importantly, although a length-dependent effect on longitudinal growth is mechanistically plausible, the supporting evidence remains inconclusive. While immobilization studies and recent human resistance-training research (Wolf et al., 2025) suggest that training at longer muscle lengths may favor longitudinal adaptation, evidence from animal training models outside of immobilization studies are less consistent. Neither Uçar et al. (2024) nor Butterfield and Herzog (2006) demonstrated significant differences in longitudinal adaptation between groups trained at different muscle lengths. Notably, Butterfield and Herzog (2006) suggested that adaptation may be more closely related to fiber strain than to overall MTU strain. Therefore, the extent to which muscle length independently determines sarcomerogenesis, and the mechanical mechanisms through which it may do so, remain uncertain. If longitudinal adaptation is not primarily length-driven, greater average increases in SSN following MAX than SUBMAX training, while not statistically different between groups, may instead reflect differences in the magnitude of tension experienced by load-bearing structures, such as cross-bridges and titin. Greater force production during MAX contractions may have provided a greater tension-related stimulus despite potentially greater fascicle shortening. However, whether activation-dependent titin stiffening scales with contraction intensity or is offset by changes in sarcomere length during contraction, remains unclear. Consequently, the specific structures mediating longitudinal adaptation cannot be determined from the present data.

### Methodological Considerations

Several points should be considered when interpreting these findings. First, while there were clear effects of training, the modest sample size may have limited statistical power to detect between-group differences (training × group interaction) in SSN, particularly given the variability in SSN measurements. Observed power for the interaction was 0.30 for the MG and 0.26 for the soleus (requiring ∼35 animals/group to reach 1-*β* of 0.8). Similarly, Uçar et al. (2024) observed a seemingly large difference in SSN increases between long (∼32%) and intermediate (∼12%) muscle length training, yet this difference was not statistically significant. Second, small differences in joint positioning during hindlimb fixation may have introduced variability in FL and SL measurements; however, SSN, which reflects sarcomere number rather than architecture at a single joint, should be less susceptible to this limitation. Third, the lateral gastrocnemius (LG), a major contributor to plantar flexion torque and power, was not harvested for morphological analysis. Consequently, its adaptations and potential differences in SSN between groups remain unknown, limiting our ability to relate the observed morphological adaptations in the MG and soleus to changes in whole plantar flexor mechanics. Finally, the absence of an ultrasound control for mechanical measurements prevents training-induced adaptations from being fully distinguished from maturation or repeated testing effects in these still-growing rats.

## Conclusions

We showed that six weeks of maximal and submaximal isometric training increased fascicle length and serial sarcomere number in both the medial gastrocnemius and soleus, demonstrating that isometric contractions can promote longitudinal muscle growth. SSN increased in both muscles, and while not statistically different between training intensities, the average increase was approximately twofold greater following MAX than SUBMAX training (Figure. 3), suggesting that maximal contractions may provide a more potent stimulus for sarcomerogenesis. Maximal training also elicited substantially greater improvements in maximal shortening velocity and peak power, demonstrating its superiority for velocity-dependent functional adaptations. Collectively, these findings suggest that maximal isometric training may provide a more effective stimulus for longitudinal muscle growth and mechanical performance.

## Acknowledgements

This project was supported by the Natural Sciences and Engineering Research Council of Canada (NSERC). We thank the Human Health Sciences Animal Care Staff for assistance with caring for our rats.

## Ethics statement

Approval was given by the University of Guelph’s Animal Care Committee and all protocols followed CCAC guidelines (AUP #4905).

## Data availability

All data generated or analysed during the study are available from the corresponding author upon request.

## Author contributions

K.C, K.M. and G.A.P. conceived and designed research; K.C. and K.M. performed experiments; K.C, K.M. and G.A.P. analyzed data; K.C, K.M. and G.A.P. interpreted results of experiments; K.C. prepared figures; K.C., K.M. and G.A.P. drafted manuscript; K.C, K.M. and G.A.P. edited and revised manuscript; K.C, K.M. and G.A.P. approved final version of manuscript.

## Supplementary Material

**Figure S1.**
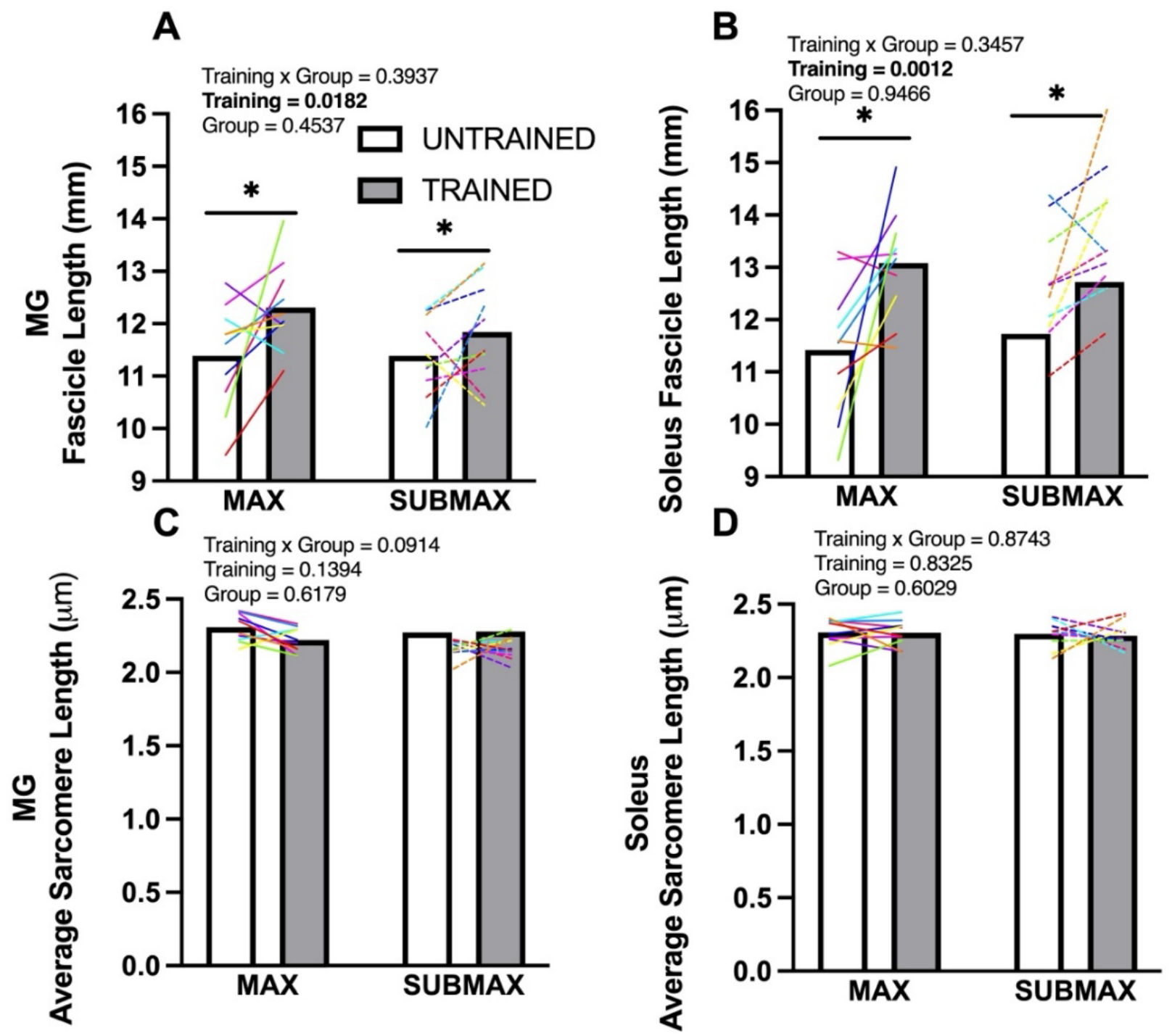
Changes in fascicle length of the MG (**A**) and soleus (**B**), and average sarcomere length of the MG (**C**) and soleus (**D**) between the untrained (right; white bars) and trained (left; shaded bars) leg in the MAX and SUBMAX groups (n=10/group). * Indicating a significant increase in fascicle length from untrained to trained leg (P < 0.05). Multicolored lines represent individual rats with solid lines representing MAX and dashed lines representing SUBMAX. **Results:*Medial Gastrocnemius:*** In the MG, FL demonstrated no significant training × group interaction (P = 0.3937; η^2^p = 0.041; 90% CI [0, 0.24]). However, there was a significant main effect of training (P = 0.0182; η^2^p = 0.27; 90% CI [0.028, 0.49]; Fig. 9A), whereby FL increased by ∼9% in the MAX group and ∼4% in the SUBMAX group. There was no significant effect of group (P = 0.4537; η^2^p = 0.032; 90% CI [0, 0.22]). Average SL showed no significant training × group interaction (P = 0.0914; η^2^p = 0.150; 90% CI [0, 0.38]; Fig. 9C ) nor main effects of training (P = 0.1394; η^2^p = 0.117; 90% CI [0, 0.34]) or group (P = 0.6179; η^2^p = 0.0141; 90% CI [0, 0.18]). ***Soleus:*** Soleus FL showed no significant training × group interaction (P = 0.3457; η^2^p = 0.050; 90% CI [0, 0.25]). A significant main effect of training was observed (P = 0.0012; η^2^p = 0.449; 90% CI [0.14, 0.62]; Fig. 9B), with FL increasing by ∼16% in the MAX group and ∼9% in the SUBMAX group. There was no effect of group (P = 0.9466; η^2^p = 0.00026; 90% CI [0, 0). Average SL showed no training × group interaction (P = 0.8743; η^2^p = 0.0014; 90% CI [0, 0.085]; Fig. 9D), effect of training (P = 0.8325; η^2^p = 0.00255; 90% CI [0, 0.11]) nor group (P = 0.6029; η^2^p = 0.0153; 90% CI [0, 0.18]).

